# Population-level analyses of clinical *Coccidioides* species from New Mexico causing coccidioidomycosis

**DOI:** 10.64898/2026.12.17.774932

**Authors:** Paris S. Salazar-Hamm, Bernardo Guerra Tenório, Heather L. Mead, João Paulo Romualdo Alarcão Bernardes, Marcus de Melo Teixeira, Donald O. Natvig, Bridget M. Barker

## Abstract

Coccidioidomycosis is an emerging fungal disease in the Southwestern United States, Mexico, and arid regions of South and Central America, yet genomic characterization of *Coccidioides* populations in traditionally low-endemic regions remains limited. Here, we sequenced and analyzed eight *Coccidioides* clinical isolates from New Mexico, providing the first genomic analysis of *Coccidioides* from the state. The majority of the isolates were identified as *C. posadasii* and clustered into the proposed Texas/New Mexico/Mexico/South America (TX/NM/MX/SA) clade. Principal component analysis and ancestry coefficient analysis (LEA package) of 81 *C. posadasii* isolates revealed genetic diversity among New Mexico isolates. Both MAT idiomorphs were represented among the New Mexico isolates, indicating the potential for sexual reproduction within the regional population. Notably, New Mexico isolates were genetically distinct from neighboring Arizona populations, suggesting that observed population structure may reflect historical dispersal and biogeographic processes that do not correspond simply to geographic proximity. One *C. immitis* isolate from the Four Corners region highlights the need for additional genomic sampling to determine whether *C. immitis* occurs regionally in New Mexico versus this isolate representing a travel-acquired infection. Together, these findings demonstrate substantial genetic diversity among New Mexico *Coccidioides* and suggest that historical dispersal patterns extend beyond modern geopolitical boundaries. Expanded genomic surveillance across low-endemic regions will be critical for resolving the historical and contemporary processes shaping *Coccidioides* population structure and distribution.

## Introduction

Coccidioidomycosis is a fungal disease acquired through inhalation of airborne arthroconidia produced by the fungus *Coccidioides*. Clinical manifestations range from asymptomatic or mild respiratory illness to severe pulmonary disease and disseminated infection involving the skin, bones, or central nervous system. Although many infections resolve without treatment, coccidioidomycosis remains a significant public health concern in endemic regions because of increasing incidence, diagnostic challenges, significant healthcare expenses, and the potential for severe disease in vulnerable populations (McCotter et al., 2019; Gorris et al., 2021). Traditionally, the geographic range of *Coccidioides* was thought to be restricted to the Lower Sonoran Life Zone, encompassing regions of California, Arizona, Texas, and northwestern Mexico (Baptista-Rosas et al., 2007; Fisher et al., 2007). However, evidence indicates that the distribution of *Coccidioides* extends beyond historically recognized boundaries, and that the two known species, *C. posadasii* and *C. immitis*, occupy largely distinct geographic ranges (Engelthaler et al., 2016; Teixeira et al., 2016).

Despite the long-recognized endemicity of coccidioidomycosis in New Mexico (Davis et al., 1942; Edwards & Palmer 1957), the genome diversity and population structure of *Coccidioides* circulating in the state remain poorly characterized. This study represents the first population-scale genomic characterization of *Coccidioides* isolates from New Mexico residents. Cases previously reported from New Mexico have been attributed to both taxa, although the majority of identified infections have been associated with *C. posadasii* (Hamm et al., 2019; Salazar-Hamm et al., 2025). The first objective of this study was to further refine the population structure of *C. posadasii*, which is currently divided into three major phylogeographic groups: an Arizona population, a Texas/Mexico/South America (TX/MX/SA) population, and a Caribbean population (Teixeira et al., 2019) without representation from New Mexico. New Mexico occupies a geographic position between several recognized *Coccidioides* populations and may therefore provide important insight into regional dispersal, population connectivity, and the historical biogeography of the genus. A second objective was to determine whether *C. immitis* infections identified in New Mexico are genetically close to established California populations, suggesting infections that result from travel, or instead represent a broader geographic distribution of the species in the southwestern U.S.

## Materials and Methods

### Sample collection and genome sequencing

As first described in Hamm et al. (2019), human clinical specimens were collected from New Mexico residents diagnosed with coccidioidomycosis between 2013 and 2017. *Coccidioides* isolates were submitted to the New Mexico Department of Health Scientific Laboratory Division, where DNA was extracted using PrepMan® Ultra Reagent (Applied Biosystems, Foster City, CA) and stored at −80°C until sequencing. DNA libraries were prepared for whole-genome sequencing (WGS) using the KAPA Hyper Prep Kit for Illumina® NGS platforms with modified adapters and 8-bp index oligos (Integrated DNA Technologies, San Diego, CA) described by Kozarewa and Turner (2011) replacing those supplied with the kit, and double-sided size selection was performed after sonication. Libraries were quantified by quantitative polymerase reaction (qPCR) using KAPA SYBR® FAST ROX Low qPCR Master Mix on an Applied Biosystems™ QuantStudio™ 7 Flex Real-Time PCR System, pooled at equimolar concentrations, assessed for quality with an Agilent TapeStation 4150, quantified again by qPCR, and sequenced on an Illumina MiSeq using a v3 600-cycle kit. Due to a laboratory error during library preparation, strain identities within a single population could not be confidently preserved. Isolates were unable to be resequenced because they were not retained. Because all affected samples originated from the same population, these libraries were retained for population-level analyses but treated as anonymous isolates. Samples showing evidence of strain-level mixture based on allele frequency distributions were excluded from analyses requiring clonal genotypes. Illumina sequence reads were deposited in the NCBI Sequence Read Archive (SRA) under BioProject PRJNA873114.

### Genome assembly

Illumina paired-end reads were processed with the Automatic Assembly For The Fungi pipeline (AAFTF v0.5.0; Palmer & Stajich, 2023). Raw reads were first processed with fastp v0.23.2 to remove Illumina adapters, low-complexity sequences and duplicate reads, and to merge overlapping read pairs (Chen et al., 2018), retaining reads of at least 75 bp with a mean quality score of at least 10. A second trimming step was performed with BBDuk (BBTools), using k-mer matching to remove residual adapter sequences (k = 23, mink = 11, ktrim = r), followed by contaminant filtering using k = 27. Filtered paired-end and merged reads were assembled *de novo* with SPAdes in isolate mode (Prjibelski et al., 2020). The resulting contigs were screened for foreign, vector and adapter-derived sequences using the AAFTF fcs_screen and vecscreen modules. Additional taxonomic filtering was performed with sourmash, retaining contigs assigned to the phylum Ascomycota (Irber et al., 2024). Redundant contigs were identified by self-alignment with minimap2 through the AAFTF rmdup module (-m 500) and removed before polishing (Li, 2018). Assemblies were polished with POLCA using the filtered Illumina reads (Zimin & Salzberg 2020), after which contigs were sorted by length with the AAFTF sort module. The polished assemblies were subsequently scaffolded with RagTag v2.1.0 (Alonge et al., 2022). RagTag ordered and oriented assembled contigs according to their alignment against a reference genome, using minimap2 as the aligner with the asm5 preset (Li, 2018). The NM9 (*C. immitis*) assembly was scaffolded against the *C. immitis* RS reference genome (GCF_000149335.2), whereas the seven *C. posadasii* assemblies were scaffolded against *C. posadasii* strain Silveira 2022 (FungiDB release 68; GenBank assembly GCF_018416015.2).

### SNP calling and phylogenetic analysis

Single-nucleotide polymorphism (SNP) profiles of the *Coccidioides posadasii* New Mexico isolates were compared against available datasets in Supplementary Table 1 using the Northern Arizona SNP Pipeline (NASP, Sahl et al., 2016). Trimmomatic v0.36 was first used to remove poor-quality reads and Illumina adapters (Bolger et al., 2014). Then reads were aligned to the *C. posadasii* Silveira reference genome (GCA_000170175.2, Teixeira et al., 2022) using BWA-MEM (Li, 2013). The reference genome was self-aligned with NUCmer to identify and mask duplicated regions prior to SNP calling (Kurtz et al., 2004). Variant sites were identified across all isolates and compiled into a concatenated SNP matrix for downstream phylogenomic analyses. Prior to genotyping, reads were locally realigned around indels using the RealignerTargetCreator and IndelRealigner tools in GATK v3.2-2 (McKenna et al., 2010; DePristo et al., 2011). SNPs were then called with the GATK UnifiedGenotyper, specifying sample_ploidy = 1 to reflect the haploid genome of *Coccidioides*, with the heterozygosity prior (het) set to 0.01 to increase sensitivity for true variant sites (Maxwell et al., 2019). Variant calls were further filtered using the following thresholds: QD = 2.0, FS_filter = 60.0, MQ_filter = 30.0, MQ_Rank_Sum_filter = −12.5, and Read_Pos_Rank_Sum_filter = −8.0. Sites were additionally excluded if coverage fell below 5X or exceeded the 99th percentile of the genome-wide coverage distribution. For phylogenomic inference, the combined dataset comprised 101 genomes, including 81 *C. posadasii* and 20 isolates assigned to *C. immitis*. After excluding the artificial reference sequence, 3,518 invariant positions were removed from the 508,558-site alignment, yielding 505,040 variable SNP sites. Maximum-likelihood phylogenetic inference was performed using IQ-TREE v2.2.2.6 (Minh et al., 2020), with ModelFinder selecting the TVM+F+ASC+R3 substitution model, incorporating ascertainment bias correction for the SNP-only alignment. Branch support was assessed using 1,000 ultrafast bootstrap replicates with bootstrap refinement (-bnni) and 1,000 SH-aLRT replicates. The resulting phylogeny was visualized and formatted in FigTree v1.4.4 by midpoint rooting. ChatGPT (GPT-6, OpenAI) and Claude (Opus 5.5, Anthropic) were used to assist with figure formatting, graphical refinement, and the preparation of publication-quality visualizations. Figure accuracy, underlying data, and final presentation were independently reviewed and verified by the authors.

### Principal component analysis

Genome-wide population structure was investigated using 81 *Coccidioides posadasii* isolates. The NASP-derived dataset comprised 239,703 variant sites, of which 235,020 biallelic SNPs were retained after excluding multiallelic variants, indels, and invariant positions. Haploid genotypes were encoded as 0/1 and filtered for minor allele frequency (MAF) ≥0.01 and ≤20% missing data per site, with a maximum of 50% missing data per isolate. No missing genotypes remained. To reduce marker redundancy, linkage disequilibrium (LD) pruning was performed using PLINK v1.9 (Chang et al., 2015), with haploid calls temporarily represented as homozygous diploid genotypes. A sliding window of 50 SNPs, advanced by five SNPs, and an r^2^ threshold of 0.2 retained 71,221 SNPs. Then, principal component analysis (PCA) was performed in R v4.5.2 on mean-centered haploid genotypes without variance scaling, using eigendecomposition of the sample cross-product matrix. Variance explained was calculated from the corresponding eigenvalues, and isolates were plotted by geographic origin along PC1 and PC2.

### Population structure sNMF

Individual ancestry coefficients were estimated with the sparse non-negative matrix factorization algorithm (sNMF; Frichot et al., 2014) implemented in the Bioconductor package LEA (Frichot and François, 2015). Analyses were run with ploidy set to 1, for K = 1 to 10, with 20 independent runs per K and a regularization parameter (α) of 100. The best K was chosen as the first value at which the cross-entropy curve plateaued, defined as the smallest K within 1% of the global minimum, and was taken as the best-supported model for the population structure of *C. posadasii*. Ancestry proportions were displayed as bar plots in ggplot2 (Wickham, 2016), with isolates ordered by their dominant ancestral cluster and clusters labeled according to the geographic origin of the isolates they predominantly comprised.

### Identification of mating loci

We inferred the mating type (MAT) locus of each isolate by mapping the assemblies to MAT1-1 (AH015916.2) and MAT1-2 (XM_001246634). We considered a MAT locus detected when it had an identity ≥99% and a coverage of ≥50% (Fonseca et al., 2026).

## Results and Discussion

Here, we sequenced and analyzed eight *Coccidioides* genomes from clinical isolates from New Mexico, generating the first population level analysis from the state. Genome assembly size range was between 26.92 to 30.67 Mbp consistent with chromosomal assembly of *C. posadasii* strain Silvera (28.2 Mbp; Teixeira et al., 2022). Genome coverage was 41.0-67.0 with an average of 52.2. Consistent with our previous report based on multi-locus sequence typing (Hamm et al., 2019; Salazar-Hamm et al., 2025), our genomic dataset reflects that the majority of clinical isolates from New Mexico are *C. posadasii* (n = 7, 87.5%), while only one was *C. immitis* (NM9).

A maximum-likelihood phylogenetic tree structured with 101 *Coccidioides* genomes (81 *C. posadasii* and 20 *C. immitis*) was used to visualize evolutionary relationships among and between New Mexican clinical isolates. All *C. posadasii* sequences from New Mexico lie within the newly proposed Texas/New Mexico/Mexico/South America (TX/NM/MX/SA) clade (Figure 1a). However, the sequences from New Mexico do not form a monophyletic New Mexico clade, suggesting gene movement within the TX/NM/MX/SA lineage rather than a single expansion. This is in contrast with apparently highly clonal populations such as those from Brazil (Eulálio et al., 2024) and Venezuela (Teixeira et al., 2019).

**Figure 1.**
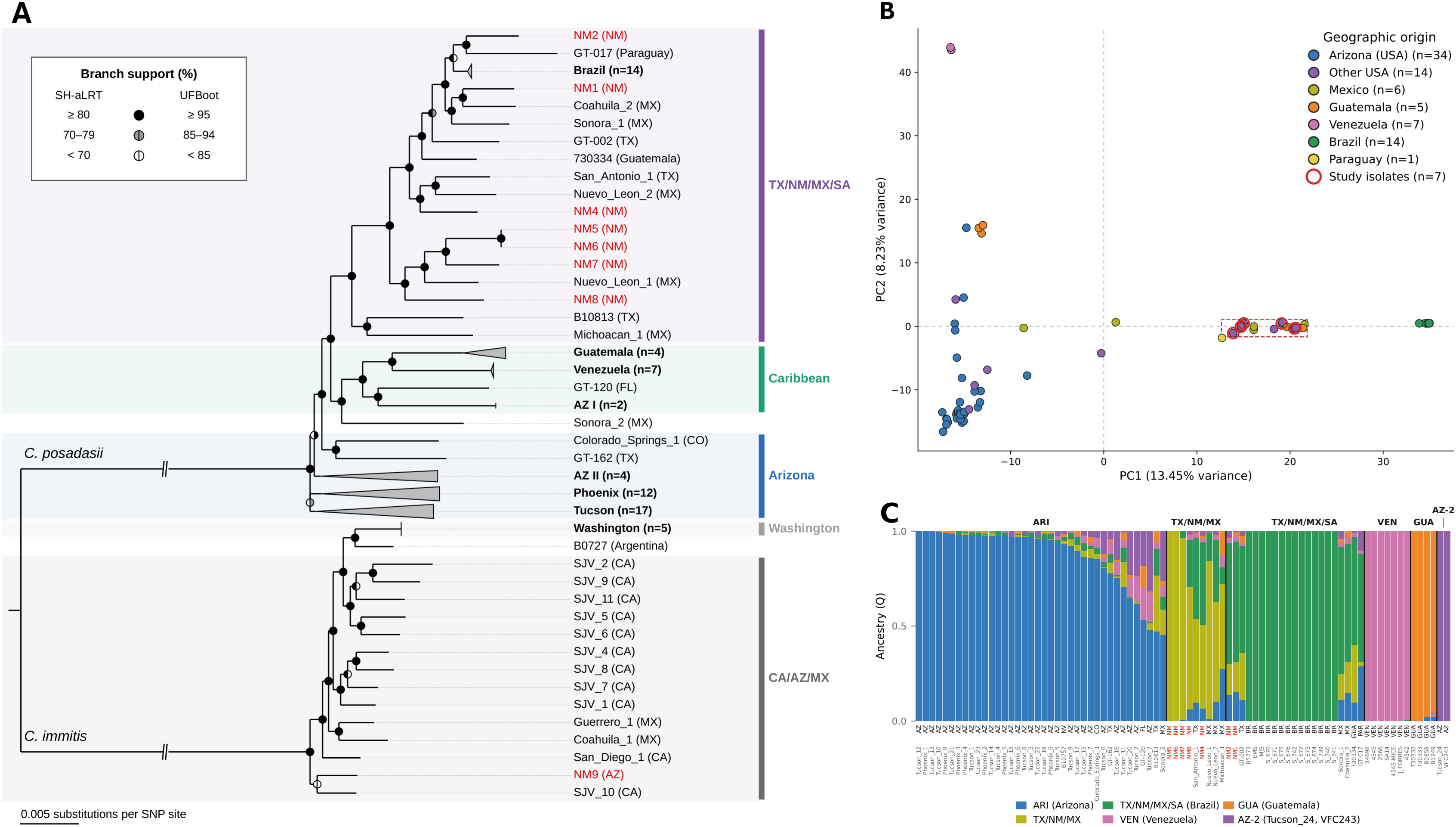
Phylogenomic relationships of *Coccidioides* isolates from New Mexico within global genetic diversity. **(A)** Maximum-likelihood phylogeny of 101 *Coccidioides* genomes (81 *C. posadasii* and 20 *C. immitis*) inferred from 505,040 genome-wide variable SNP sites using IQ-TREE 2.2.2.6 under the TVM+F+ASC+R3 model. Branch support was assessed using 1,000 SH-aLRT and 1,000 ultrafast bootstrap (UFBoot) replicates, with bootstrap refinement. Split circles indicate SH-aLRT (left) and UFBoot (right), with shading representing support categories as defined in the inset. Long interspecific branches are truncated (//). Geographically related monophyletic groups are collapsed into triangles, with genome counts in parentheses; coloured bars indicate major geographic populations. Isolates sequenced in this study (NM1, NM2 and NM4–NM9) are highlighted in red, including NM9 within *C. immitis*. Scale bar, 0.005 substitutions per SNP site. **(B)** Principal component analysis (PCA) of 81 *C. posadasii* genomes based on 71,221 genome-wide SNPs retained after linkage disequilibrium pruning (r^2^ = 0.2). Haploid genotypes were mean-centered without variance scaling. Each point represents an isolate, coloured according to geographic origin. Isolates sequenced in this study (n = 7) are highlighted by red open circles. PC1 and PC2 explain 13.45% and 8.23% of the genetic variance, respectively. The dashed red rectangle highlights the region containing the study isolates and geographically related reference isolates. Isolates within the Other USA subpopulation include: New Mexico (n = 7), Texas (n = 4), Nevada (n = 1), Colorado (n = 1), and Florida (n = 1). **(C)** Population structure of *Coccidioides posadasii* inferred by sNMF. Ancestry proportions were estimated for 81 *C. posadasii* genomes using 71,221 LD-pruned biallelic SNPs. Each vertical bar represents one genome, and colored segments indicate the ancestry coefficient (Q) assigned to each inferred component. The K = 6 solution is shown, corresponding to the first cross-entropy plateau and resolving six major ancestry components associated predominantly with Arizona (ARI), Texas/New Mexico/Mexico (TX/NM/MX), Texas/New Mexico/Mexico/South America, mainly Brazil (TX/NM/MX/SA), Venezuela (VEN), Guatemala (GUA), and a minor Arizona-associated cluster (AZ-2). Isolates are ordered by predominant ancestry and labelled by geographic origin; New Mexico isolates are identified individually (red). The plot shows strong population structure within *C. posadasii*, while also revealing admixed genomes across regional groups.

Historical and recent sexual reproduction and recombination is further evidenced by the presence of both mating loci (MAT1-1 and MAT1-2) in New Mexico populations (Table 1).

**Table 1.** Summary statistics for the genome assembly of clinically-derived *Coccidiodides* from New Mexico.

| **Isolate** | **Species** | **Depth** | **Assembly length (Mbp)** | **Scaffolds** | **Longest scaffold (bp)** | **N50** | **MAT-Loci** | **SRA** |
|---|---|---|---|---|---|---|---|---|
| NM1 | *C. posadasii* | 46.3 | 27.72 | 162 | 8,560,905 | 8,389,836 | MAT1-2 | SRR21280275 |
| NM2 | *C. posadasii* | 67.0 | 30.67 | 303 | 9,269,634 | 7,288,641 | MAT1-1 | SRR21280264 |
| NM4 | *C. posadasii* | 62.2 | 30.10 | 267 | 8,227,952 | 7,847,774 | MAT1-1 | SRR21280269 |
| NM5 | *C. posadasii* | 56.5 | 27.35 | 107 | 8,499,481 | 7,146,887 | MAT1-1 | SRR21280263 |
| NM6 | *C. posadasii* | 46.4 | 27.49 | 122 | 8,302,422 | 7,723,741 | MAT1-1 | SRR21280271 |
| NM7 | *C. posadasii* | 51.9 | 27.26 | 120 | 8,136,969 | 8,082,726 | MAT1-1 | SRR21280266 |
| NM8 | *C. posadasii* | 46.0 | 26.92 | 110 | 8,146,031 | 8,000,197 | MAT1-2 | SRR21280272 |
| NM9 | *C. immitis* | 41.0 | 28.15 | 81 | 8,299,813 | 3,973,913 | MAT1-2 | SRR21280273 |

Population-level analyses of *C. posadasii* using 71,221 high-quality SNPs found that neither PC1 (13.45% of the variation) nor PC2 (8.23% of the variance) clearly explained geographic structuring (Figure 1b). While the PCA did reveal some distinct geographic clustering (Venezuela, Guatemala, and Brazil populations), samples from different geographic regions were broadly interspersed in principal component space, rather than forming either a north-south or east-west axis. This suggests that geographic location does not correspond to a strong pattern of differentiation captured by the major axes of genetic variation. This picture might be confounded by travel-acquired cases, but it could also reflect dispersal and population-genetic patterns that are much more complicated than a single introduction, consistent with results reported previously for *C. posadasii* in Colorado, Nevada, and Utah (Fonseca et al., 2025).

Ancestry admixture analysis revealed six *C. posadasii* populations in which New Mexico isolates fell into two populations: TX/NM/MX/SA, dominated by Brazilian isolates, and TX/NM/MX (Figure 1c). Notably, New Mexico isolates share little ancestry with Arizona lineages (Figure 1c). Despite being neighboring states, New Mexico isolates are largely distinct from Arizona *Coccidioides* populations (Figure 1). The relationships among New Mexico, Texas, and Mexico isolates could be due to similar ecological conditions including sharing the Chihuahuan Desert (New Mexico and Mexico) and the Western High plains (New Mexico and Texas). This suggests that the Arizona clade may represent a more geographically and environmentally restricted population than currently appreciated, influenced by the Sonoran Desert with its winter rain and late summer monsoons. Isolating *Coccidioides* from environmental sources (e.g., soil and wildlife) is necessary to anchor populations in geographic space for finer resolution.

One isolate (NM9) was identified as *C. immitis* (Figure 1a), clustering with SJV_10 from California. The isolate came from a patient living in the Four Corners Region (southwestern corner of Colorado, southeastern corner of Utah, northeastern corner of Arizona, and northwestern corner of New Mexico). Although Utah has reported the presence of both *Coccidioides* species in the state (Fonseca et al., 2025; Johnson et al., 2014), it remains unclear whether Utah or New Mexico (NM9) reflects local- or travel-acquired infection. If both species exist naturally in the Four Corner’s Region, there may be opportunities for hybridization, which has been previously documented within the genus (Neafsey et al., 2010, Maxwell et al., 2019).

This study builds on growing interest in coccidioidomycosis in historically low-endemic states, offering an opportunity to better understand historical and contemporary patterns of pathogen dispersal that remain poorly understood (Fonseca et al., 2025; Oltean et al., 2019). Additional genome sequences are needed to refine historical dispersal patterns that are clearly not reflective of modern state and country boundaries. Genomic sampling from historically under sampled regions such as New Mexico improves resolution of *Coccidioides* population structure and provides a stronger framework for reconstructing dispersal and identifying geographic sources of infection. Expanded genomic resources for *Coccidioides* will provide a foundation for improving diagnostic tools (Segovia-Mota et al., 2026) and supply empirical data to inform predictive models of pathogen emergence.

## Acknowledgements

The authors would like to thank Pascale Leonard and Pamela Morden and the New Mexico Department of Health State Laboratory Division, General Microbiology Section for providing sample DNA.

## Author Contributions

Conceptualization: PSS-H, HLM, DON, BMB

Investigation: PSS-H, HLM, PL, DON, BMB

Formal Analysis: PSS-H, BG, HLM, MMT

Visualization: BG, JPRAB

Funding Acquisition: BMB Writing - Original draft: PSS-H

Writing - Review & Editing: BG, HLM, JPRAB, MMT, PL, DON, BMB

## Institutional Review Board Statement

NA

## Informed Consent Statement

NA

## Data Availability Statement

Raw reads were deposited in the NCBI Sequence Read Archive (SRA) under BioProject PRJNA873114.

## Figure Legends and Supplemental Materials

**Supplementary Figure 1**. Cross-entropy analysis of population structure in *Coccidioides posadasii*. Cross-entropy values obtained from sparse non-negative matrix factorization (sNMF) across K = 1–10 ancestral populations, with 20 independent runs per K. Grey points represent individual runs, whereas black points and error bars summarize variation across runs. Cross-entropy decreased sharply at lower K values before approaching a plateau. K = 6 (blue) was selected as a parsimonious representation of population structure.

**Supplementary Figure 2**. Changes in cross-entropy between successive ancestral population models. Paired differences in cross-entropy (ΔCE × 10^−3^) between consecutive K values (K + 1 versus K) across 20 sNMF runs. Grey points represent individual paired comparisons, and black points with error bars summarize differences across runs. Negative values indicate improved predictive performance with increasing K. The transition from K = 5 to K = 6 (blue) marks the approach to a cross-entropy plateau, beyond which additional ancestral populations provide limited improvement.

**Supplementary Table 1**. Accession numbers, species identification, and geographic origin for all Coccidioides genomes used in this study. Accession numbers correspond to entries in the NCBI Sequence Read Archive (SRA). Geographic origin refers to the state or country where the isolate was originally collected.

